# Structural characterization of the serotype-converting, temperate *Shigella* phage SfV

**DOI:** 10.64898/2026.12.10.773055

**Authors:** Hailey R. Kerns, Sundharraman Subramanian, Sarah M. Doore

## Abstract

Bacteriophage SfV is a temperate, serotype-converting phage of *Shigella flexneri* with a mosaic genome containing structural genes homologous to different bacteriophage morphologies. Using cryo-electron microscopy and protein modeling, the architecture of the mature SfV virion was characterized. High-resolution reconstructions and atomic models were obtained for the capsid (3.05 Å), neck (3.07 Å), helical tail (3.05 Å), baseplate (3.06 Å), and short tail fibers (3.26 Å). The T = 7 capsid is composed of the major capsid protein gp5, which adopts the conserved HK97-like fold and exhibits distinct inter-subunit interactions between and within pentameric versus hexameric capsomers. Mass spectrometry analysis and the unresolved N-terminal region of major capsid protein gp5 suggests possible proteolytic processing during capsid maturation. The neck consists of the dodecameric portal and head–tail adaptor complexes followed by the hexameric head-closure, tail-completion, and collar proteins, with the collar extending toward and contacting the proximal tail sheath. The contractile tail is composed of tail tube and sheath proteins arranged helically, terminating with a Mu-like baseplate composed of the tail tube initiator, baseplate hub, and tail spike, surrounded by six peripheral wedges. Twelve short tail fibers extend from the baseplate: two are associated with each baseplate wedge subunit 3 in upward and downward orientations. Together, these findings reveal the structural organization of SfV and provide insight into the architecture of temperate bacteriophages.

**Importance:** Bacteriophages are viruses that infect bacteria and some, known as temperate phages, can integrate their genome into their host’s genome during lysogenic infection. *Shigella flexneri*, a bacterium responsible for the intestinal disease shigellosis, can have its surface O-antigen modified by temperate bacteriophages, including SfV. These bacteriophages contribute to bacterial diversification through lysogenic conversion, letting *Shigella* escape immune neutralization or detection, yet relatively few have been structurally characterized at near-atomic resolution. In this study, we used high-resolution cryo-electron microscopy to examine the architecture of the mature SfV virion. We identified how its structural proteins are organized, including twelve short tail fibers that extend from the baseplate and likely mediate bacterial attachment. These findings provide new structural information about temperate bacteriophages and establish a foundation for understanding how their components contribute to viral infection.

## Introduction

Bacteriophages, also known as phages, are viruses that infect bacteria and have important applications in medicine, agriculture, food, and biotechnology industries (1, 2). *Shigella* is the causative agent of bacillary dysentery, or shigellosis, and is one of the leading causes of diarrheal mortality worldwide (3, 4). The polyphyletic *Shigella* genus is comprised of *S. boydii*, *S. dysenteriae*, *S. sonnei*, and *S. flexneri*, which are closely related to *Escherichia coli* (5, 6). Despite this relatedness, *Shigella* has had fewer phages characterized than *E. coli* (7). *Shigella* phages can be categorized into a few main subfamilies: the T4-like myovirus *Tevenvirinae*, the T1-like siphovirus *Tunavirinae*, and the FelixO1-like myovirus *Ounavirinae* (7). Some *Shigella* phages are short-tailed podoviruses, such as Sf6 (8), but they spread over multiple subfamilies (7). Many of the original *Shigella* phages, including SfI, SfII, SfIV, SfV, Sf6, SfX, Sf101, and SfMu, are temperate and were isolated by inducing clinical strains of virulent *S. flexneri*. Phage SfV was induced from the *S. flexneri* strain EW595/52, a clinical isolate with serotype 5a (9).

Temperate phages can integrate into bacterial genomes through site specific recombination at the phage genome *att*P site and bacterial chromosome *att*B site via cross-over. The *att*P and *att*B regions share a homologous sequence, known as the common core, where the recombination takes place (10, 11). The O-antigen of lipopolysaccharides (LPS) determines the *S. flexneri* serotype, which can affect antigenicity (12–14). Serotype Y, the base version of *S. flexneri*’s O-antigen, is comprised of tetrasaccharide N-acetylglucosamine–rhamnose–rhamnose–rhamnose repeating units which makes the characteristic polysaccharide backbone of all *S. flexneri* serotypes except serotype VI (9, 15). SfV, like many other temperate *S. flexneri* phages, encodes O-antigen modifying enzymes (9). The glucosyl transferase gene (gtr) of SfV encodes a 417 amino acid polypeptide that causes partial serotype conversion of *S. flexneri* from serotype Y to type V antigen, serotype 5a (16). Following SfV lysogenization, the O-antigen is modified through glucosylation of rhamnose II in the tetrasaccharide repeat via an α1,3 linkage. The serotype conversion genes of SfV, *gtrA*, *gtrB*, and *gtrV*, are located downstream of the *att*P site and preceded by the *int* and *xis* genes which are involved with phage genome integration/excision with the bacterial chromosome (10, 16, 17). The GtrB protein produces the lipid-linked sugar donor, undecaprenyl-phosphate–β-glucose (UndP-β-Glc), for O-antigen modification while GtrA flips UndP-β-Glc to the periplasmic side where GtrV then transfers the glucosyl residue to the O-antigen repeat unit (18–22).

Bacteriophage SfV integrates into the *thrW* gene of *S. flexneri* and has a similar genome organization to bacteriophage lambda (9, 23). However, it was suggested that SfV has a non-canonical structural gene organization, as the head and tail genes seem to originate from both sipho– and myophage morphology groups, respectively (23). Prior work determined that SfV is a myophage with a long, contractile tail and an icosahedral capsid (23). How the proteins encoded by its distinct head and tail modules were organized in the mature virion, however, remained unresolved. This analysis elucidates how the distinct structural components of *S. flexneri*-infecting bacteriophage SfV interact within the virion and contributes to a better understanding of phage morphology and morphogenesis (9, 23).

## Results

SfV exhibits a relatively minimalist architecture (**Fig. 1A**), with a map of the structural genes shown in **Fig. 1B**. The T = 7 capsid is approximately 648 Å in diameter and is composed solely of the major capsid protein (MCP, gp5). The triangulation (T) number describes the arrangement of quasi-equivalent MCP subunits within an icosahedral capsid, with T corresponding to the number of subunit positions within each icosahedral asymmetric unit. It is calculated as T = h² + hk + k², where h and k define the lattice steps between adjacent fivefold vertices; therefore, a conventional icosahedral capsid contains 60T MCP subunits (24). The neck region is about 195 Å wide and contains the portal, head–tail adaptor, head-closure, tail-completion, and collar proteins. The contractile tail then extends by approximately 1,108 Å and consists of a central tail tube surrounded by a tail sheath. At the distal end, a baseplate approximately 202 Å in diameter contains a central core consisting of the tail tube initiator, hub, and spike proteins surrounded by six peripheral wedges constituted by baseplate wedge subunit proteins, similar to the organization observed in bacteriophage Mu (25). Twelve short tail fibers, approximately 144 Å long, extend from the peripheral wedges, with six oriented upward and six downward. The overall architecture of SfV resembles that of the minimal myophage Pam3 (26).

**Fig. 1.**
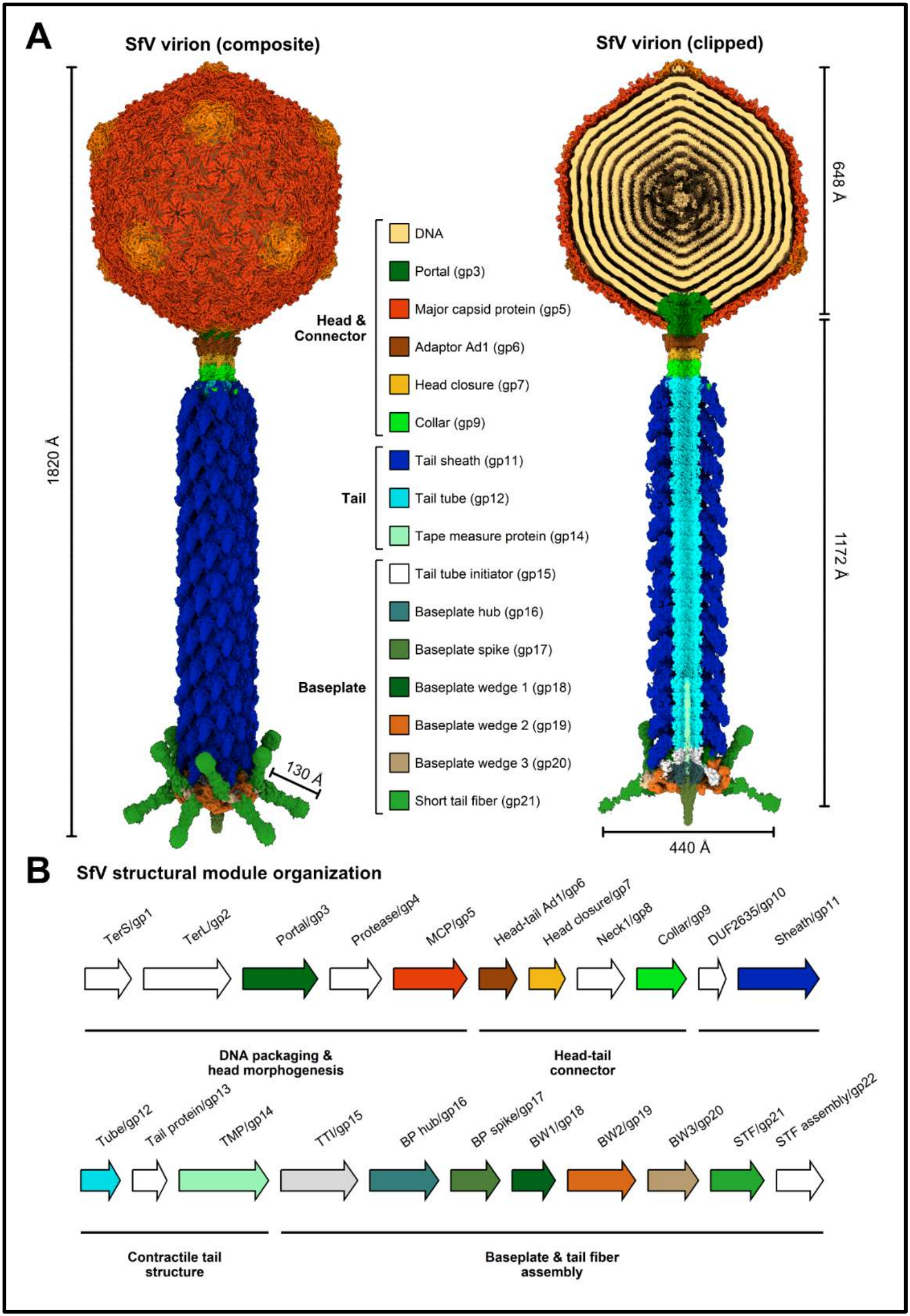
Composite cryo-EM reconstruction of the SfV virion. A) Composite reconstruction from the icosahedral capsid, C6 neck, helical tail, and C3 baseplate maps color zoned by their respective protein models. The tape measure protein assignment was inferred based on a small amount of modeled density. B) Gene map of the SfV structural operon.

The asymmetric unit, the smallest repeating unit of a symmetric structure, for the T=7 capsid of SfV contains seven copies of the major capsid protein (MCP, gp5): six in a hexamer and one subunit of a pentamer (**Fig. 2A**). The MCP adopts an HK97-like fold composed of the N-arm, E-loop, P-domain, and A-domain (27), which are highlighted by domain-specific colors in **Fig. 2B**. The N-terminal ∼100 amino acids could not be modeled into the density, suggesting the SfV MCP may contain a delta domain. The delta domain was first described in phage HK97^36-38^. In HK97, this 102-residue N-terminal region of the protein serves as a scaffold during assembly but is cleaved and removed during the maturation process. To investigate whether SfV may also use a delta domain, mass spectrometry analysis was conducted on whole particles. Mass spectrometry analysis of the 409-aa major capsid protein identified 20 unique peptides with 1,177 total spectra and 58.9% sequence coverage (**Table S1**). Only nine spectra were detected within the N-terminal region before residue 116, with spectral counts increasing substantially around residues 125–143. These results suggest that the N-terminal region may be less abundant relative to the remainder of the mature MCP. Like HK97, SfV also encodes a head maturation protease (gp4) directly upstream of the gp5 MCP (9). Combined, the reduced detection of N-terminal residues and presence of an adjacent maturation protease suggest that the SfV MCP may undergo similar N-terminal delta domain processing during capsid maturation, although additional experiments are needed to confirm this (**Fig. 2B**).

**Fig. 2.**
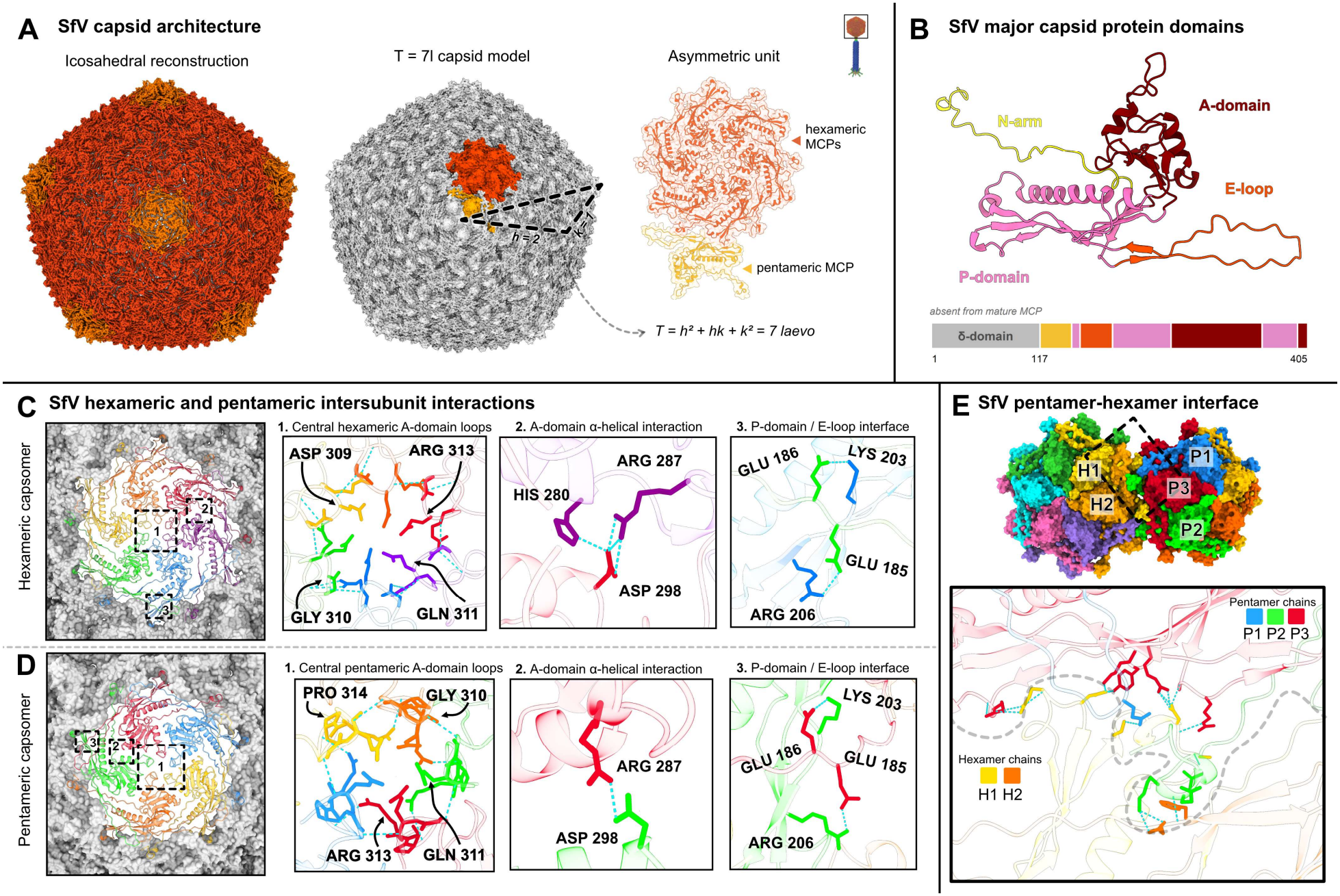
SfV capsid architecture and major capsid protein (MCP) interactions. A) Icosahedral reconstruction of the SfV capsid and surface representation of the T = 7l (laevo) capsid lattice model, with a single asymmetric unit highlighted. B) Structure of the mature MCP monomer, colored according to the canonical HK97-fold domains. The accompanying linear domain map depicts the corresponding domain organization across the MCP sequence. The N-terminal δ-domain (residues 1–116) is shown in gray to denote its absence from the mature virion. C-D) Views of a MCP hexamer or pentamer, with individual capsid proteins distinguished by chain-specific colors. Cyan dashed lines indicate predicted hydrogen bonds identified by geometric analysis in ChimeraX. The enlarged views in panels C and D show the same three structural regions in the hexameric and pentameric capsomers to allow direct comparison of their interaction patterns. E) Interactions at the hexamer-pentamer interface. Pentameric and hexameric MCPs are distinguished by chain color and separated by a dashed boundary for clarity; predicted hydrogen bonds are shown as cyan dashed lines. The residues shown are selected examples of the broader network of MCP–MCP contacts within and between capsomers.

### Interactions between MCP subunits within and between capsomers

During assembly, capsid proteins oligomerize to form pentamers or hexamers. These oligomers, more generally known as capsomers, arrange symmetrically to construct the capsid. Examination of the interfaces between capsid proteins revealed both conserved and capsomer-specific interactions. Three representative regions of contact between two capsomer environments are shown in **Fig. 2C-D**: 1) the central A-domain loops formed by residues 309–314; 2) an A-domain α-helical interaction involving Arg287, Asp298, and His280; and 3) a P-domain/E-loop interaction involving Lys203–Glu186 and Arg206–Glu185. These regions are a few examples of the multitude of MCP-MCP contacts within each capsomer.

A prominent set of interactions is formed by residues 309 through 314, whose loops converge around the sixfold and fivefold axes. In the hexamer, oppositely charged Asp309 and Arg313 form repeated inter-subunit links between adjacent MCPs (28). The corresponding site-1 panels show this same central A-domain loop region in the hexameric and pentameric capsomers, allowing direct comparison of the interactions formed in the two environments (**Fig. 2C-D**, site 1). In hexamers, the electrostatic interactions between A-domain loops are apparent salt bridges between Asp309 and Arg313. Additional hydrogen bonds are formed between the backbone amide of Gly310 and the backbone carbonyl of Gln311 in the neighboring MCP. This Gly310–Gln311 interaction (∼2.87 Å) is retained in the pentamer, but the repeated Asp309–Arg313 interaction network is absent. Instead, Arg313 forms a hydrogen bond with the backbone carbonyl oxygen of Pro314 in the adjacent MCP (∼2.31 Å), which is repeated between neighboring subunits around the fivefold axis. This rearrangement is visible in **Fig. 2D** (pentameric site 1), which highlights the Arg313–Pro314 interaction that replaces the repeated Asp309–Arg313 interaction observed in the hexamer (**Fig. 2C**, hexameric site 1). Thus, the loops containing residues 309 through 314 contribute to inter-subunit association in both capsomer types but form unique associations within the pentameric and hexameric conformations.

A second inter-subunit interaction involves Arg287 and Asp298 and is present in both capsomer types, specifically located in the A-domain α-helical interfaces (**Fig. 2C**, site 2). In the hexamer, Asp298 forms hydrogen bonds with both Arg287 and His280 of the adjacent MCP at approximately 2.77 and 2.95 Å, respectively. While the Arg287–Asp298 interaction is also present in the pentamer, the additional His280–Asp298 hydrogen bond is not. The corresponding pentameric view in **Fig. 2D** highlights this comparison.

Lastly, a third inter-subunit interaction occurs between the Lys203 and Arg206 of one MCP with the Glu186 and Glu185 of the adjacent MCP. This interaction, indicated as site 3 in **Fig. 2C-D**, occurs between the P-domain and E-loop, respectively. In the pentamer, hydrogen bonds form between Lys203 and Glu186 (∼2.60 Å), plus Arg206 and Glu185 (∼2.59 Å). In both cases, the interacting residues carry opposite charges and likely form salt bridges across the MCP–MCP interface. Corresponding Lys203–Glu186 and Arg206–Glu185 interactions are also present at the hexameric MCP interface, indicating that this charged region is maintained in both capsomer environments. Unlike the capsomer-specific changes observed at sites 1 and 2, the site-3 interaction pattern is conserved between the pentameric and hexameric capsomers examined here.

The three regions highlighted in **Fig. 2C-D** illustrate different degrees of conservation across the two capsomer environments. The central 309–314 loop undergoes a reorganization in its interaction pattern, the Arg287–Asp298 interaction is retained while the additional His280–Asp298 contact is lost in the pentamer, and the Lys203–Glu186/Arg206–Glu185 P-domain/E-loop network is maintained in both capsomer types.

### The pentamer-hexamer interface

In addition to interactions between MCP subunits within individual capsomers, an extensive connective network occurs between MCPs of neighboring pentameric and hexameric capsomers. Analysis of the interface between just one pentameric MCP and one neighboring hexameric MCP identified 76 close contacts and 15 hydrogen bonds distributed across multiple regions of the two subunits. These values describe the pairwise contact between these two MCPs specifically and do not represent the complete set of interactions across the broader pentamer–hexamer capsomer intersection shown in **Fig. 2E**. Several involve oppositely charged residues, including Arg387 of the pentameric MCP and Asp214 of the neighboring hexameric MCP (∼2.87–2.93 Å), Arg373–Glu376 (∼2.91 Å), and Lys199–Asp378 (∼3.17 Å). The potential salt bridges they form also contribute to the pentamer–hexamer connection. The close positioning of these oppositely charged side chains provides electrostatic support across the pentamer–hexamer contact. Additional hydrogen bonds involve Tyr364–Asp378 (∼2.76–2.82 Å), Arg160–Asp214 (∼2.96 Å), and Gly159–Asp214 (∼2.85 Å).

Surrounding this focal pentamer–hexamer contact, three pentameric MCPs (P1 through P3 in **Fig. 2E**) converge on the focal hexameric MCP (H1), while an adjacent hexameric MCP (H2) also extends into the same interaction region. Thus, multiple MCPs from both capsomer types reach into this interface and contribute to the local interaction network. The P1 pentameric MCP contributes a hydrogen bond between Glu179 and Ser208 of the H1 hexameric MCP (∼2.58 Å), while the P2 pentameric subunit contributes additional hydrogen bonds involving Thr128 with Ser215 (∼3.11 Å) and Ala216 (∼2.95 Å) of the H1 subunit. The H2 hexameric MCP further contributes to this region through a backbone-mediated Phe190–Glu123 hydrogen bond (∼2.58 Å) and interactions between Asp189 and Lys124 (∼3.04–3.41 Å). The oppositely charged Asp189 and Lys124 residues likely form a salt bridge within this region. These contacts, shown in **Fig. 2E**, illustrate that the local pentamer–hexamer interaction is formed by the convergence of multiple MCPs from both capsomers rather than an isolated pairwise MCP contact.

Overall, both pentameric and hexameric MCPs use several of the same regions to establish contacts with neighboring subunits while altering individual interactions within these regions. The Lys203–Glu186/Arg206–Glu185 network and Arg287–Asp298 interaction are retained in both capsomer environments. By contrast, the 309–314 loop is reorganized, with repeated Asp309–Arg313 interactions in the hexamer and Arg313–Pro314 interactions in the pentamer. The additional His280–Asp298 interaction is also specific to the hexameric interface in the structures analyzed. The contacts highlighted here contribute to MCP–MCP stabilizing interactions that span the SfV capsid lattice, though they illustrate only a portion of the contacts between neighboring pentameric and hexameric capsomers.

### The head-tail connector (neck) region

The neck region of SfV is ∼195 Å in diameter and includes the dodecameric portal and head-tail adaptor protein complex, followed by the hexameric head closure and collar proteins. These proteins form the transition between the fivefold capsid vertex and the six-fold, helical tail composed of tail tube and tail sheath proteins. The portal occupies the capsid-proximal portion of the neck region and attaches to the head-tail adaptor, which is followed by the head closure, and collar proteins toward the tail. The asymmetric unit for the neck contains two copies each of the portal (gp3) and head-tail adaptor (gp6) proteins, followed by one copy each of the head-closure (gp7) and collar (gp9) proteins, then includes representative tail tube (gp12) and sheath (gp11) subunits (**Fig. 3A**). The asymmetric unit repeats 6 times to form the whole complex. The portal protein can be divided into the canonical wing, stem, clip, and crown domains. Within the dodecamer, the wing at residues 48-197 and 295-356 forms the capsid-proximal portion of the portal, while the stem (198–217 and 276–294) and clip (218–275) domains extend toward the adaptor. Finally, the crown domain at residues 357-400 projects toward the capsid interior. Just below the portal, the comparatively simple head-tail adaptor protein (gp6) is predominantly composed of a helical bundle from residues 1–101, followed by a short C-terminal hook at residues 102–107 (**Fig. 3B**). The portal–head-tail adaptor interface in **Fig. 3B** also shows multiple predicted hydrogen bonds between the two proteins.

**Fig. 3.**
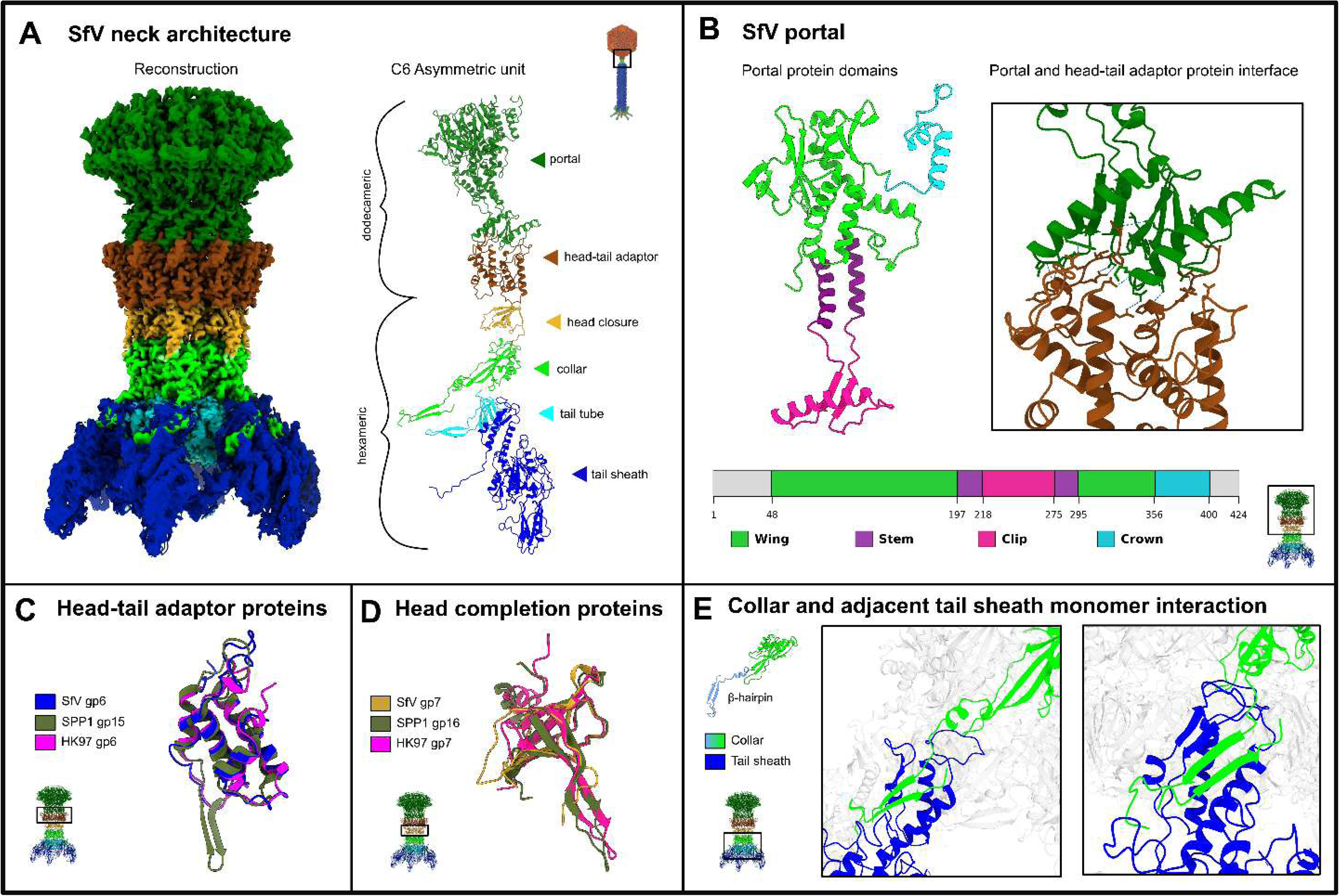
Structural organization of the SfV head-tail connecting region. A) Cryo-EM reconstruction of the SfV neck colored by protein and the corresponding C6 asymmetric unit protein model shown as a cartoon representation. The asymmetric unit contains two copies each of the portal and head–tail adaptor proteins and one copy each of the head-closure and collar proteins. B) Model and linear domain map of the portal protein (gp3) colored by structural domain. The enlarged view highlights ChimeraX predicted hydrogen bonds (cyan dashed lines) between the portal (green) and head–tail adaptor (brown) proteins. C) Structural alignment of the SfV head–tail adaptor protein with homologs from bacteriophages SPP1 and HK97. D) Structural alignment of the SfV head-closure protein with homologs from SPP1 and HK97. E) Representation of the SfV collar protein, highlighting the extended β-hairpin (residues 140–186) that projects towards an adjacent tail sheath. Enlarged views show the interface between the collar (green) and an adjacent tail sheath subunit (gp11, royal blue). A schematic indicates the location of the collar–sheath junction within the virion.

Based on structural comparisons between SfV head-tail connector proteins and structurally related proteins from siphoviruses SPP1 and HK97, there are several conserved features. Structural comparisons shown in **Fig. 3C** of the SfV head–tail adaptor protein (gp6) with SPP1 gp15 (olive) and HK97 gp6 (pink) indicate similarities in their overall folds. The SfV head-closure protein (gp7) was also compared with the corresponding head-completion proteins of SPP1 (gp16) and HK97 (gp7) and is presented in **Fig. 3D**. These comparisons highlight the overall structural similarity of the corresponding connector proteins across three phages despite differences between the protein sequences.

The SfV collar protein (gp9) contains an extended β-hairpin spanning residues 140–186 that projects from the main body of the protein toward the neighboring tail sheath. A focused view of the collar–tail-sheath junction in **Fig. 3E** shows that the collar contacts its adjacent sheath subunit directly which provides an additional structural support that transitions the neck to the beginning of the contractile tail.

### The helical, contractile tail

The contractile tail, composed of the tail tube and tail sheath proteins, is ∼1108 Å in length and concludes with a baseplate complex that is ∼202 Å in diameter. The tail tube proteins form the central channel of the tail and are surrounded by tail sheath proteins. Both proteins assemble helically along the longitudinal axis of the tail, producing the extended tail architecture observed in the mature virion. Top views of both the complete helical tail and a single helical layer show the arrangement of the sheath proteins surrounding the central tube (**Fig. 4A)**.

**Fig. 4.**
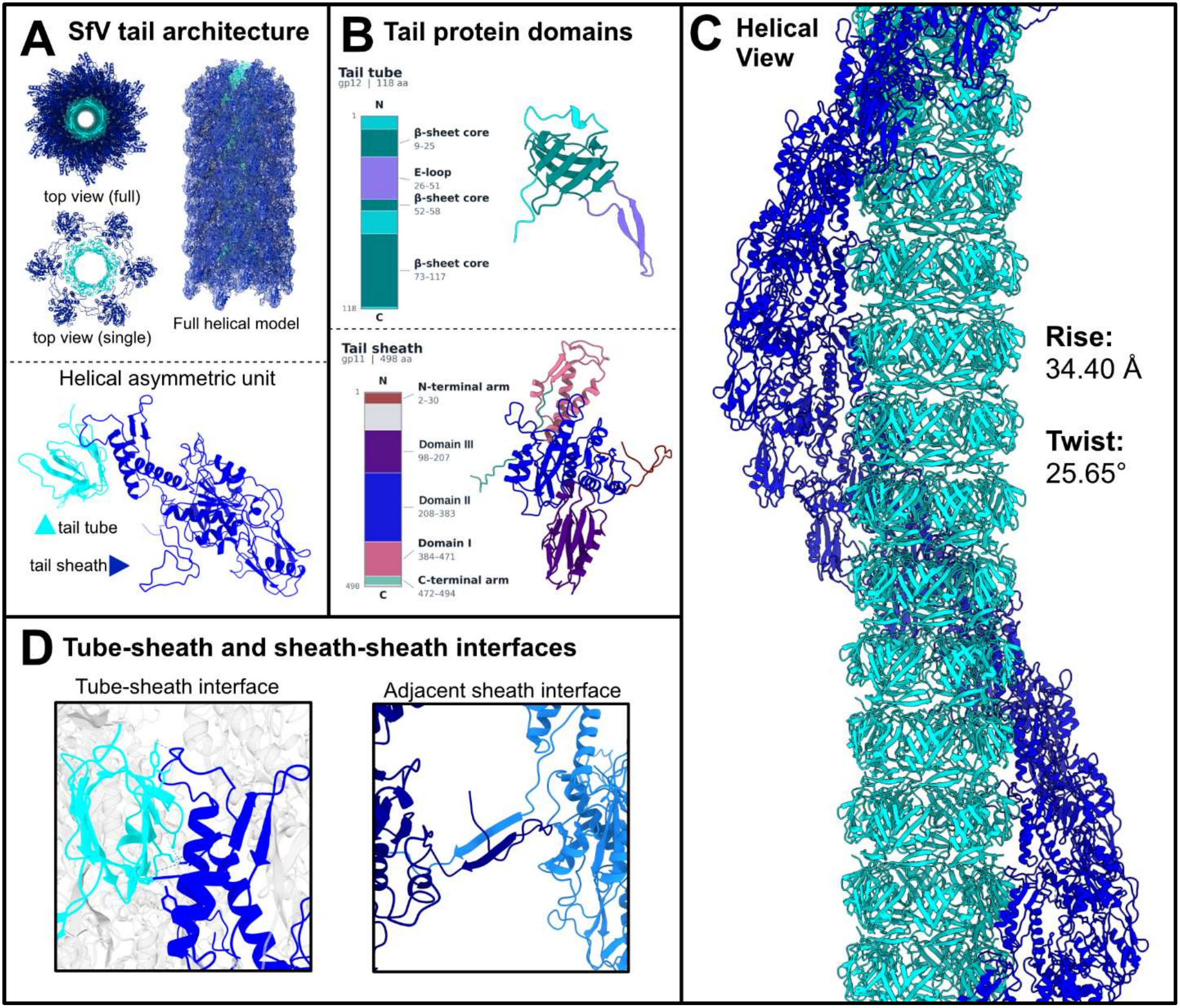
Structural organization of the SfV helical, contractile tail. A) Top views of the complete tail assembly and a single helical layer are shown alongside a side view of the full helical model. A representative helical asymmetric unit containing the tail tube and tail sheath proteins is shown below. B) Linear residue maps and corresponding domain-colored ribbon representations are shown for the tail tube (top) and tail sheath (bottom). Gray regions in the linear maps indicate residues not assigned to the annotated structural regions. C) Tail sheath proteins (blue) surround the central tail tube (cyan) with a rise of 34.40 Å and a twist of 25.65°. D) Enlarged ribbon representations of selected inter-subunit interfaces within the helical tail. The tube–sheath interface (left) shows contacts between the tail tube (cyan) and tail sheath (blue), including an α-helix on the inner surface of the sheath positioned against the tube, with surrounding proteins shown in translucent gray. The adjacent sheath interface (right) shows the relative positioning of neighboring sheath subunits, distinguished by dark and light blue, and highlights an extended β-strand contact consistent with the proposed N– and C-terminal arm “handshake” interaction.

The tail tube and sheath also contain distinct structural domains that contribute to the organization of the helical tail. The individual tail tube (cyan) and tail sheath (blue) proteins are shown within the helical asymmetric unit (**Fig. 4A**) and as domain-colored structures (**Fig. 4B**) to illustrate their distinct folds and relative orientation within the assembled tail. The assembled SfV tail has a helical rise of ∼34.40 Å and a twist of ∼25.65° which defines the repeating arrangement of tube and sheath subunits along the tail (**Fig. 4C)**. The tail tube protein contains a three-stranded antiparallel β-sheet, with an extended E-loop between strands 1 and 2. The β-sheet includes residues 9–25, 52–58, and 73–117, while the E-loop spans residues 26–51 (**Fig. 4B**). The tail tube E-loop projects from the β-sheet-rich core and contributes to the interactions formed with other tail tube and tail sheath proteins. At the tube–sheath interface, an α-helix on the inner surface of the tail sheath contacts the tail tube (**Fig. 4D**).

The tail sheath protein is organized into multiple domains surrounding the tube, including an N-terminal arm (residues 2–30), domain III (98–207), domain II (208–383), domain I (384–471), and a C-terminal arm (472–494) (**Fig. 4B**). The N– and C-terminal arms of the tail sheath protein extend from the multidomain sheath core and form β-strand “handshake” interactions with neighboring sheath subunits, connecting the sheath proteins within the helical structure (**Fig. 4D**). Together, domains III, II, and I form the main body of each sheath subunit surrounding the central tail tube. At the distal end of the tail, the tube and sheath terminate at the proximal baseplate.

### The central baseplate complex

The core of the baseplate consists of the tail tube initiator (gp15), baseplate hub (gp16), and baseplate assembly protein V, also known as the spike or baseplate puncturing device (gp17). The tail tube initiator forms a hexamer, whereas the baseplate hub and spike each form trimers (**Fig. 5A**). Similar to bacteriophage Mu, a trimeric section of the tape measure protein is located above the spike protein (25). The density attributed to the tape measure protein lies between the hub and the spike proteins, but only a short segment of the tape measure protein could be modeled and was therefore not included in the final atomic model for SfV. Though not included here, the resolved density between the hub and spike is consistent with the tape measure protein extending into the central baseplate region, similar to the organization described for bacteriophage Mu (25). Together, these proteins form the central core of the baseplate, with the tail tube initiator positioned immediately below the tail tube followed by the trimeric hub and spike proteins. The central baseplate proteins form a continuous path from the tail into the distal puncturing apparatus or spike. The six-fold tail tube initiator region forms the top portion of the baseplate core, making the transition from tail tube to baseplate.

**Fig. 5.**
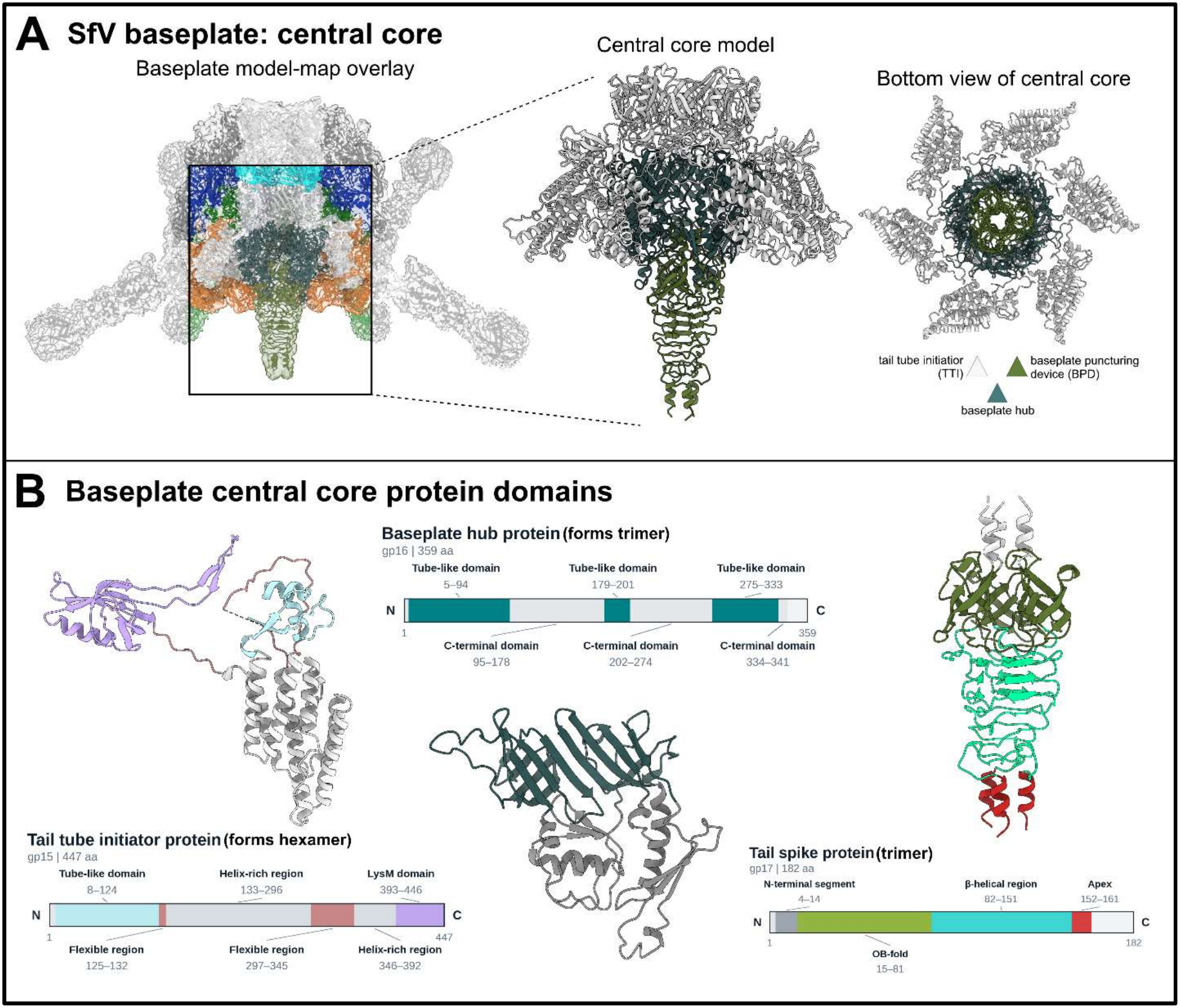
Structural organization of the SfV central baseplate complex. A) A model–map overlay of the baseplate is shown on the left, with the central region highlighted by a black box and the surrounding baseplate components shown in translucent gray. An enlarged side view of the central baseplate region is shown in the middle, followed by a bottom view on the right. The central complex consists of the hexameric tail tube initiator (gp15 – white), trimeric baseplate hub (gp16 – dark teal), and trimeric spike (gp17 – olive green). B) Domain-colored ribbon representations and corresponding linear residue maps are shown for the tail tube initiator (left), baseplate hub (middle), and tail spike (right). The corresponding residue maps illustrate the sequence organization of these structural regions.

The tail tube initiator (TTI) contains an N-terminal tube-like domain (residues 8–124), followed by a larger helix-rich region comprising residues 133–296 and 346–392. Two flexible regions, interrupt these more structured domains, while a LysM domain occupies the C-terminal residues 393–446 (**Fig. 5B**). The tube-like domain lies immediately beneath the tail tube and provides structural continuity between the helical tail and the baseplate core, whereas the remaining domains extend outward into the baseplate assembly.

The hub then extends toward the spike, which occupies the most distal position along the central axis. **Fig. 5B** illustrates that the baseplate hub can likewise be divided into two interspersed structural regions: a tube-like domain rich in β-sheets, formed by residues 5–94, 179–201 and 275–333; and a more flexible, α-helix and loop-rich domain comprised of residues 95–178, 202–274, and 334–341. The tube-like region continues the organization along the central tail–baseplate axis and positions the hub between the TTI and distal spike complex.

The distal spike contains several recognizable structural regions arranged sequentially along the baseplate axis (**Fig. 5B**). Following the short N-terminal segment, an OB-fold spans residues 15–81 and is followed by a β-helical region spanning residues 82–151, with the distal apex formed by residues 152–161. The remaining distal tip residues could not be resolved sufficiently for atomic modeling. Regardless, this organization places the β-helical region and modeled apex at the distal end of the baseplate puncturing device, with the central complex surrounded by six peripheral baseplate wedges.

### The peripheral baseplate complex

The outer portion of the baseplate is referred to as the peripheral region (**Fig. 6A**). Each of the six peripheral baseplate wedges contains three different protein types comprising four polypeptide subunits (**Fig. 6B**). The SfV baseplate wedge subunit 2 (BW2, gp19) is similar to phage Mu BW2 (gp47) and likewise forms dimers (25). Bound to each dimer is a subunit of BW1 (gp18, dark green) and BW3 (gp20, tan). Each wedge is associated with two trimeric short tail fibers (STFs, green) formed by gp21—one fiber projecting downward and another projecting upward—for a total of twelve STFs around the core. The STFs are approximately 144 Å long. **Fig. 6B** also illustrates how the repeating units are organized around the core to form the peripheral baseplate complex.

**Fig. 6.**
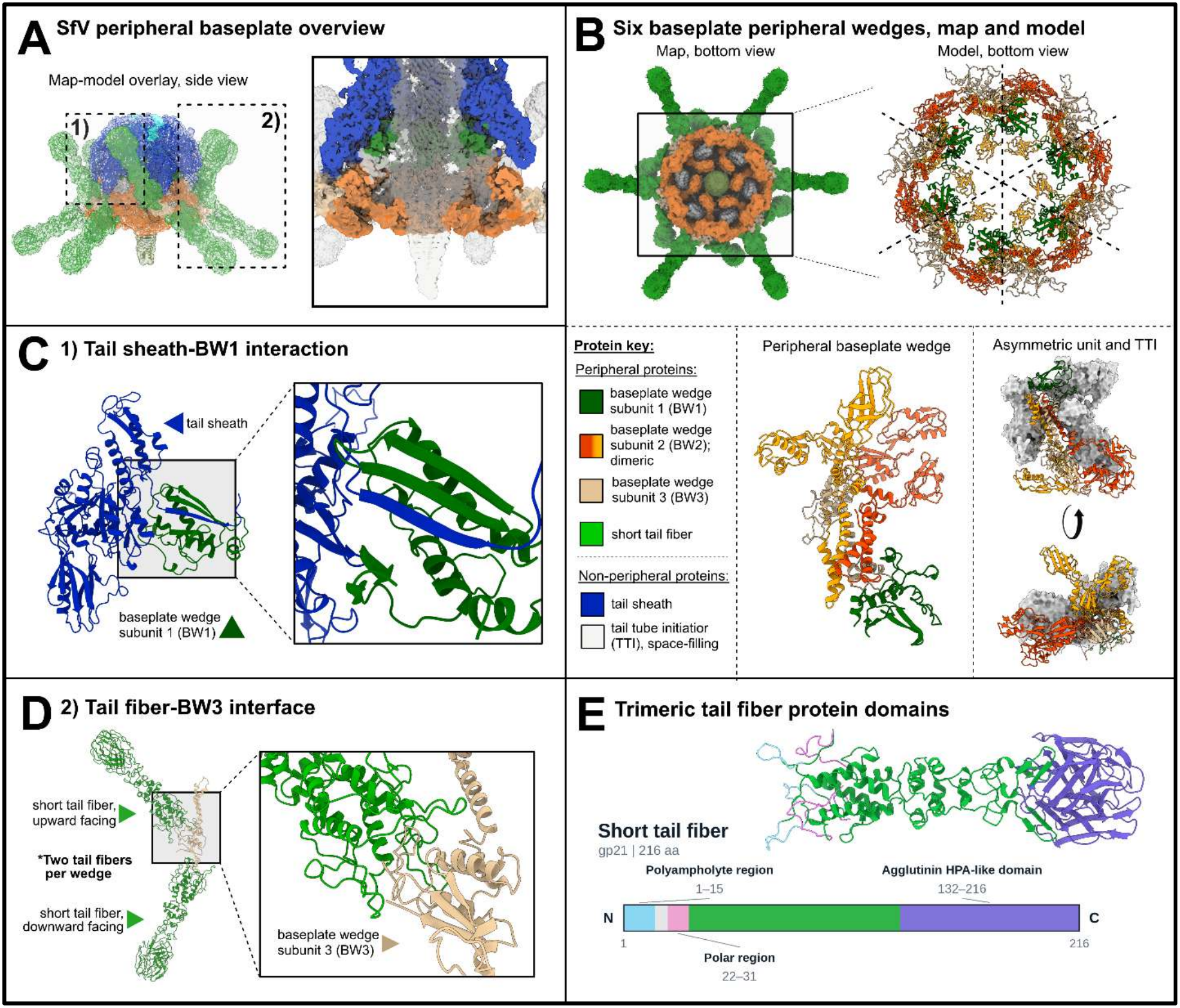
Structural organization of the SfV peripheral baseplate complex. A) A side-view model–map overlay of the baseplate is shown on the left, with dashed boxes identifying 1) the tail sheath–BW1 interface shown in C and 2) the short tail fiber–BW3 interface seen in D. An enlarged view of the peripheral baseplate region is shown on the right with the central core grayed out. B) Bottom views of the baseplate density map and atomic model show the radial arrangement of the six wedges that form around the central core. An individual peripheral wedge consists of one baseplate wedge subunit 1 (BW1, gp18; dark green), two copies of baseplate wedge subunit 2 (BW2, gp19; orange), and one baseplate wedge subunit 3 (BW3, gp20; tan). Two orientations of the wedge asymmetric unit surrounded by the tail tube initiator (TTI, gp15; gray, space-filling representation) illustrate the association between the peripheral wedge and central baseplate. C) Interaction between BW1 and the tail sheath (gp11; blue). The zoomed-in region shows the interface between β-strands of BW1 and the terminal arm of the tail sheath protein (β-sheet augmentation interaction). D) Association between BW3 and the short tail fiber (gp21; green). E) A domain-colored ribbon representation of trimeric gp21 and a corresponding linear residue map show the N-terminal polyampholyte region, polar region, and C-terminal agglutinin HPA-like domain. The rest of the structure is shown in green.

Selected interactions in **Fig. 6B-D** show how the wedge proteins contact the tail sheath, tail tube initiator, and the short tail fibers. Baseplate wedge 1 extends toward the proximal tail-sheath region, while the wedge assembly is partially surrounded by the tail tube initiator (**Fig. 6B**). The tail sheath particularly interacts with with β-strands from BW1, which appear to associate with the terminal arms of adjacent sheath subunits through β-sheet augmentation (**Fig. 6C**), consistent with the conserved interaction described in bacteriophages Mu and Milano (25, 29). A short tail fiber contacts the outer portion of BW3 and projects away from the baseplate (**Fig. 6D**).

**Fig. 6E** shows the several distinct regions of this putative receptor-binding tail fiber is organized into several distinct regions (**Fig. 6E**): the N-terminus contains a short polyampholyte region (residues 1–15), followed by a polar region spanning residues 22–31, while a lectin-binding agglutinin HPA-like domain occupies residues 132–216. HPA-like domains share structural similarities with Helix Pomatia Agglutinin, a carbohydrate-binding lectin (30). The polyampholyte region contains both positively and negatively charged residues, while the adjacent polar region contains hydrophilic residues capable of forming hydrogen bonds (31–33). The position of the fibers around the six repeating baseplate wedges places these domains at the periphery of the baseplate, where the fibers extend away from the central core. The six BW1–BW2^2^–BW3 wedges and twelve associated STFs form a radially organized receptor-binding structure surrounding the central hub and spike.

## Discussion

Previous studies of the temperate *Shigella flexneri* bacteriophage SfV characterized its genome, serotype-converting activity, and predicted structural proteins, but the detailed organization of its mature virion remained unresolved (9, 23). Genomic analyses suggested that SfV possesses a mosaic structural module where DNA packaging and capsid morphogenesis genes shared similarities with those of siphophages, while the tail genes are more closely related to those of phage Mu and other contractile-tailed myophages (9, 23). In this study, cryo-EM reconstructions and protein modeling of the SfV capsid, neck, helical tail, central and peripheral baseplate, and short tail fibers allowed for the characterization of the organization and interactions of individual structural proteins within the mature SfV virion. These structures reveal conserved protein folds and assemblies along with the distinct features of SfV. Structural comparisons and InterProScan (34) domain analyses provide additional information about proteins and suggest potential functions for individual SfV protein domains involved in virion assembly and infection (25, 34, 35).

*The SfV capsid displays T = 7l symmetry and is constructed by HK97-like major capsid proteins* The SfV capsid has a T = 7 laevo (T = 7l) icosahedral lattice, measures approximately 648 Å in diameter, and is assembled from a HK97-like major capsid protein (MCP, gp5; **Fig. 2**). The highly-conserved HK97 fold contains the N-arm, E-loop, peripheral (P-) domain, and axial (A-) domain, which contribute to assembling pentameric and hexameric capsomers despite substantial sequence divergence among tailed phages (27, 36, 37). Differences in the interactions between neighboring MCP subunits, such as those shown here for SfV, suggest that conserved contact regions can accommodate the distinct geometries required at fivefold and sixfold positions. These interactions may contribute to capsid assembly and stability, although their individual contributions have not been experimentally determined (27).

A second notable feature is the poorly resolved N-terminal region of SfV gp5, approximately residues 1–117, consistent with a possible delta (δ) domain that is absent from the mature MCP model. In bacteriophage HK97, the major capsid protein contains an N-terminal delta domain that functions as an internal scaffold during procapsid assembly and is subsequently removed through proteolytic processing during maturation (37). This provides a relevant comparison for the unresolved N-terminal region of SfV gp5 and its proposed role during capsid maturation (9, 23). Earlier biochemical characterization of SfV identified gp4 as a capsid protease and found that the N-terminal sequence of an approximately 32-kDa capsid protein matched gp5 residues 116–125, suggesting that the first 115 residues were removed during capsid maturation (9, 23). In our study, mass spectrometry detected very few spectra originating before residue 116 (**Table S1**). Together, the unresolved N-terminal density, peptide distribution, and previous biochemical evidence support N-terminal processing of the SfV MCP. However, the detection of peptides before residue 116 suggests that some N-terminal sequence remains in the preparation, suggesting the precise cleavage boundary and the extent of processing have not been defined.

### The head-tail connector region links the fivefold capsid vertex with the sixfold contractile tail

The SfV neck consists of a series of protein rings that form a channel for genome passage (**Fig. 3**). The portal (gp3), head-tail adaptor (gp6), hexameric head closure (gp7), and collar proteins (gp9) connect the different symmetries of the capsid and tail assemblies, similar to head–tail connectors characterized in HK97, SPP1, and Mu (25, 35, 38).

The SfV portal protein contains the canonical wing, stem, clip, and crown domains, forming a channel through which DNA is packaged into the capsid and later exits during infection. Notably, the clip domain provides a binding site for the terminase complex during DNA packaging and subsequent binding of head completion proteins following packaging (25, 35, 39). In other structurally characterized bacteriophages, the wing domain interacts with the capsid, while the stem and associated channel loops contribute to the organization of the DNA translocation channel (39, 40). In SfV, the crown projects toward the capsid interior, the wing forms the capsid-proximal body, and the stem and clip extend toward the adaptor, placing these conserved domains at the junction where the portal connects to the remainder of the neck. Both the portal protein gp5 and head-tail adaptor protein gp6 appear to be in the HK97-like family of proteins based on InterProScan: IPR006427, IPR006944 for gp5; and IPR006450, IPR021146 for gp6.

The SfV head closure protein gp7, which connects to the head-tail adaptor protein, is similarly associated with the SPP1-like head completion family (IPR008767), whose representatives are the junction between packaged DNA and the assembled tail (35, 40). In phage SPP1, the head completion protein gp16 forms β-sheet stopper involved in retaining DNA before infection and as a docking surface for the preassembled tail (35, 40). A comparable gating function is plausible for SfV gp7 but has not been tested directly.

The SfV collar gp9 is particularly interesting because its extended β-hairpin projects toward and contacts the first adjacent sheath subunits, linking the neck to the contractile portion of the tail. InterProScan assigns gp9 to a JBD30-like tail terminator family (IPR056912, PF23840), identifying a related fold responsible for tail attachment in the protein positioned before the phage tail (34, 41). Mu also contains a hexameric tail terminator whose C-terminal region contacts the proximal sheath (25). The proposed role of the SfV collar in stabilizing the neck–sheath junction follows from its position and contacts, whereas its behavior during contraction remains unknown.

### The helical tail terminates in a simple, Mu-like baseplate

The SfV tail comprises an inner tube surrounded by a contractile sheath that extends and connects the neck to the baseplate (**Fig. 4**). The extended tail is approximately 1,108 Å long and has a helical rise of 34.40 Å and twist of 25.65°, placing the SfV architecture close to the extended arrangement described for Mu (25).

SfV gp12, belonging to the Mu gpM-like tube family (IPR019596), contains an antiparallel β-sheet-rich core and an extended E-loop that contributes to contacts within the assembled tail. Related tail tubes use β-rich subunits to build stacked rings, with loops or hairpins between rings contributing to the continuity of the tube (25, 29). The much larger sheath gp11 protein contains two terminal arms that extend between neighboring sheath proteins, while the internal domains organize contacts with the tube and the outer surface of the sheath. For the SfV tail protein gp11, InterProScan independently recognizes β-sandwich, subtilisin-like-fold, central, and C-terminal sheath-associated signatures, but these classifications describe structural similarity and do not demonstrate enzymatic activity for the subtilisin-like region (IPR035326, IPR035089, PF04984, IPR020287) (42, 43). Adjacent sheaths form an intersubunit network through β-sheet augmentation, in which N– and C-terminal extensions become part of neighboring subunits and maintain the continuous sheath lattice (25, 29, 42).

The central SfV baseplate connects the tail tube to the distal puncturing apparatus through the hexameric tail tube initiator gp15, trimeric hub gp16, and trimeric spike gp17 (**Fig. 5**). Their order and symmetry provide a transition from the sixfold tube to the threefold spike, a recurring arrangement among contractile-tailed phages and related contractile injection systems (25, 44, 45). InterProScan further identifies families related to Mu’s tube initiator, hub, and central spike, reiterating the similarities between SfV and Mu tails.

SfV tail tube initiator (TTI) protein gp15 begins with a tube-like region followed by helix-rich regions, separated by flexible intervals, and ends in a LysM-like domain similar to that of Mu (**Fig. 5**) (25). The extended helical regions contact the surrounding peripheral wedges, resembling Mu gp43 and Milano gp25, whose tube-like and helical regions bridge the inner tube and the wedge assembly (25, 29). LysM is a fold found in proteins associated with peptidoglycan recognition, but the location of the SfV gp15 domain within the baseplate and the comparative structures also support a possible architectural role in wedge association, rather than an assumed direct interaction with host peptidoglycan (29). In addition, InterProScan analysis of gp15 did not detect a LysM domain; rather, its designation here comes from the comparison of SfV with the characterized phage Mu TTI folds (25). In Mu, the homologous gp43 has also been implicated in DNA circularization after infection and tail tube assembly initiation, but the corresponding biological activity has not been examined for SfV gp15 (25, 45).

The SfV hub gp16 consists of interspersed tube-like regions with homology to a Mu gp44/GpP-like hub family, including N-terminal, second-domain, β-sandwich, and C-terminal region annotations according to InterProScan (IPR049354, IPR053981, IPR023399, IPR026276) (34). The trimeric Mu gp44 hub forms a pseudo-sixfold tube-like opening that connects the tube initiator with the spike (25, 44). The distal SfV spike gp17 also matches the P2 gpV/Mu gp45-related spike families (IPR013046, IPR014462, IPR053861) and contains an N-terminal OB-like fold, a β-helical region, and an apical region with the tip of the protein facing the host (**Fig. 5**). In Mu, the similarly organized gp45 spike trimer has been investigated for host membrane binding and for the role of its terminal metal-binding region (46, 47). Comparable ion identities and activities have not been identified for SfV gp17, but it may also have a potential role in the mechanical penetration of the bacterial envelope (25) (**Fig. 5**).

Density attributable to the SfV tape measure protein (TMP; gp14) was observed between the hub and spike. Only a short segment was resolved and modeled, but this was not retained in the final atomic model. This is especially relevant to Mu, in which the C-terminal residues of its TMP gp42 were modeled between gp44 and gp45, providing direct evidence for interaction of the tape measure protein with the hub and spike (25). The analogous location of SfV density supports the idea that its TMP also extends into the central baseplate and may contribute to organization of the distal tail channel (25).

In the peripheral baseplate, the six SfV wedges contain one BW1 (gp18), two copies of BW2 (gp19), and one BW3 (gp20), giving the baseplate a repeated heterotetrameric unit similar to those resolved for Mu and Milano (**Fig. 6**) (25, 29). The two BW2 copies form the dimeric center of each wedge, flanked by one each of BW1 or BW3 on either side. In Mu, the two BW2 gp47 subunits establish contacts both within and between adjacent wedges, helping to accommodate the threefold hub within a sixfold peripheral baseplate (25). Bound to one BW2 subunit, BW1 is positioned at the interface between the peripheral baseplate and the first sheath layer, where the SfV structure shows β-sheet augmentation involving BW1 and the terminal arms of the sheath. Mu and Milano also contain this type of connection between BW1 and the sheath^35^. The conservation of this interaction suggests that SfV BW1 helps maintain the continuity of the sheath network at the baseplate (45). On the other BW2 subunit, BW3 occupies the outer region of each SfV wedge, where the short tail fibers attach (**Fig. 6**). This position corresponds to the involvement of Mu gp48 in fiber docking, although the number and arrangement of fibers differ between the two phages (25).

Each SfV wedge is associated with two oppositely oriented short fibers, resulting in twelve fibers distributed around the baseplate. By comparison, Mu has six tail fibers associated with its six wedges (25). Phage Milano also has twelve short fibers, but with more attachments (29). The short fibers of SfV also contrast with another *Shigella* phage possessing a Mu-like baseplate, Sf14 (48). Although Sf14 also possesses twelve long tail fibers, they are comprised of two sets of six fibers that differ in terms of size and protein composition.

The SfV short tail fiber gp21 has several regions that may be important for its position and receptor interactions (**Fig. 6**). Its N terminus includes a predicted polyampholyte region which contains both positively and negatively charged residues, followed by a polar region. These features may influence local flexibility, electrostatic contacts, or hydrogen-bonding interactions near the fiber attachment region, but their precise roles cannot be inferred from the sequence annotation alone. In addition, the region near the C terminus has an HPA-like agglutinin and a galactose-binding lectin family. HPA refers to Helix pomatia agglutinin, a structurally characterized lectin from a snail that binds N-acetylgalactosamine-containing carbohydrates (30). The HPA-like domain shares structural similarities with carbohydrate-binding lectins; since SfV appears to infect *S. flexneri* with specific O-antigen types, this domain may be involved in receptor recognition at the bacterial surface (16, 30, 49).

### Conclusions

Together, the structural characterization of SfV supports the mosaic organization previously proposed from genomic analyses, with conserved head and tail proteins related to those of siphophages (9, 23). The HK97– and SPP1-like capsid and head–tail connector, along with the Mu-like contractile tail and baseplate, demonstrate how structurally conserved protein assemblies form the mature SfV virion. Although these structures share similarities with other characterized bacteriophages, SfV also possesses distinct architectural features, including the interactions between the collar and sheath, the organization of the central baseplate, and the twelve short tail fibers arranged in opposing orientations around the peripheral baseplate. These differences suggest that conserved structural proteins can maintain similar overall architectures while possessing variations in their domain organization and interactions that may contribute to differences in virion assembly and infection (25, 29). Future studies examining receptor binding, targeted mutations of individual proteins, and cryo-electron tomography of phage–host interactions could provide additional insight into how these structural features contribute to host recognition, genome delivery, and infection.

## Materials and Methods

### Production and purification of SfV

SfV was induced from *S. flexneri* serotype 5a, strain EW 595/52 (courtesy of Dr. François-Xavier Weill, Institut Pasteur) following the protocol in Huan 1997 (16, 49) (Gene 195: 207-216) with modifications. Briefly, a single colony of EW 595/52 was inoculated into 5 mL of Lysogeny Broth (LB) and incubated at 37°C overnight, with shaking. The culture was centrifuged at 3,000 x g for 8 min, then resuspended in 2.5 mL of 10 mM MgSO4. The resuspension was transferred to a 125 mL flask and spread thin over the bottom. The bacteria were exposed to UV radiation for 30 seconds by placing the flask atop a UV transilluminator. Next, 50 mL of LB was added to the flask, which was wrapped in foil to protect it from light. The culture was incubated at 37°C with shaking for 5 hr, then lysed overnight with 2 mg/mL lysozyme. This lysate was filtered through a 0.45 µm filter, then centrifuged at 13,000 x g for 45 min. The phage pellet was gently resuspended in 2 mL of SfV phage buffer (10 mM Tris-HCl pH 7.5, 10 mM MgSO4) on an orbital rocker.

The resulting phage stock was further purified by ultracentrifugation. Phage resuspension was layered onto a 20% sucrose cushion atop a 1.4/1.6 ρ step cesium (CsCl) gradient, then centrifuged for 3 hr at 30,000 RPM (∼109,300 x *g*) in a SW 55 Ti rotor at 18°C. After centrifugation, the thin, white phage bands were extracted with a needle and syringe, then dialyzed against a total volume of 2 L phage buffer, exchanged once, for 24 hr using a 10 kDa molecular weight cutoff dialysis cassette. After quantification, the dialyzed phage were further concentrated to 10^11^ PFU in 20 uL using an Amicon microfuge spin column with a 100 kDa molecular weight cutoff at 14,000 x g.

### Mass spectrometry

To determine the identity of structural proteins in the virion, proteins from 50 uL of concentrated SfV particles were precipitated with 10% TCA. After resuspending the proteins in 1x reducing SDS gel loading buffer, the entire contents were loaded onto a 12.5% SDS-PAGE gel. Electrophoresis proceeded until the sample just entered the separation portion of the gel. The protein band was immediately cut out of the gel with a clean razor and sent to the University of Florida Proteomics and Mass Spectrometry Core. The sample was washed once with buffer, treated with 10 mM TCEP and 2-chloroacetamide, and digested with trypsin/lys-C overnight. Peptides were eluted, lyophilized, and desalted via ZipTip. The sample was then analyzed via an EvoSep One interfaced with a timsTOF fleX MS and compared to a reference database of SfV protein-coding sequences (GenBank accession <u>NC_003444.1</u>). Data were analyzed with Scaffold 5 (Proteome Software). A complete table of all proteins detected is presented in **Supplementary Table 2**.

### Cryo-electron microscopy sample preparation, data collection, and data processing

3.5 µL of concentrated phage SfV was aliquoted onto R2/2 Quantifoil Au300 grids (Electron Microscopy Solutions) that were glow discharged for 45 s in a Pelco Easiglow glow discharging unit at 30 Pa. Using a Vitrobot Mark IV operating at 4°C and 100% humidity, the samples were plunge frozen in liquid ethane with a blot force of 1, wait time of 10 s, and blot time of 5 s. Data was collected at the Michigan State University Cryo-EM Facility with a Titan Krios equipped with a Falcon 4i direct electron detector operating at 300 keV with a post-column FID (10 eV slit width) using electron event representation (EER) sampling. A total of 13,319 movies were collected at 81,000× nominal magnification (1.51 Å/pixel), with 40 frames over 9.07 s for a total dose of 40 e^−^/Å^2^.

Using CryoSPARC v4.7.1 (50), the 13,219 micrographs underwent Patch Motion Correction and Patch CTF Estimation then were subsequently processed to create capsid, portal, helical tail, baseplate, tail fiber, and whole tail maps (**Table 1**). All CryoSPARC reconstruction workflows are shown in **Supplementary Figs. S1-S5**. Particles were selected and extracted from the micrographs, followed by 2D classification to identify suitable particle classes for further processing. Initial three-dimensional volumes were generated using ab initio reconstruction, and selected capsid particles were subjected to homogeneous refinement with icosahedral (I1) symmetry. The final capsid reconstruction contained 265,868 particles and reached a resolution of 3.05 Å.

**Table 1.** Data collection and processing statistics for SfV maps, including their respective EMDB and PDB accession numbers.

| **Data Collection and Processing** | **Capsid** | **Neck** | **Helical Tail** | **Baseplate** | **Tail Fiber** | **Whole Tail** |
|---|---|---|---|---|---|---|
| EMDB ID | EMD-77851 | EMD-78566 | EMD-78567 | EMD-78568 | EMD-78665 | EMD-78599 |
| PDB ID | 36TR | 37WQ | 37WR | 37WS | 37ZL | – |
| # micrographs | 13,319 | 13,319 | 13,319 | 13,319 | 13,319 | 13,319 |
| # final particles | 265,868 | 93,165 | 282,861 | 53,094 | 53,094 | 113,432 |
| Symmetry imposed | I1 | C6 | C1,<br>Rise 34.40 Å<br>Twist 25.65° | C3 | C1 | C3 |
| Å Resolution (FSC<sub>0.143</sub>) | 3.05 | 3.07 | 3.05 | 3.06 | 3.26 | 5.07 |
| Contour | 0.423 | 0.183 | 0.201 | 0.236 | 0.169 | 0.0835 |

To resolve the unique portal-containing vertex, particles from the icosahedral capsid refinement were re-extracted using an enlarged box size of 1,000 pixels, Fourier cropped to 500 pixels and subjected to icosahedral symmetry expansion. The location of the portal-containing vertex was selected using ChimeraX (28), and the particle coordinates were shifted to center the region using the Volume Alignment Tools utility in CryoSPARC (50). A cylindrical focus mask encompassing the portal–neck region was generated in UCSF Chimera (51) and resampled onto the experimental volume grid. The mask was subsequently low-pass filtered and soft padded in CryoSPARC (50). The recentered particles were re-extracted and subjected to focused 3D classification to isolate the portal-containing region. Selected particles were further refined with C6 symmetry, yielding a neck reconstruction at 3.07 Å resolution.

For the helical tail reconstruction, an initial subset of 2,000 micrographs was used for blob picking, particle extraction, and 2D classification. Three selected 2D classes were used as templates for particle picking across the full dataset, yielding 2,459,072 candidate particles. Following additional extraction and 2D classification, ten classes containing 282,861 particles were selected for further processing. Helical symmetry searches were performed to determine suitable rise and twist parameters, followed by helical refinement and evaluation of alternative symmetry parameters. The final helical tail reconstruction contained 282,861 particles and reached a resolution of 3.05 Å.

For the baseplate reconstruction, particles were initially selected manually from 24 micrographs and subjected to 2D classification. A selected class was used for template picking across the complete dataset, yielding 1,344,343 candidate particles. Following additional processing, homogeneous refinement of 114,512 particles with C1 symmetry yielded a 3.18 Å reconstruction. Volume Alignment Tools were then used to recenter the reconstruction, and 114,422 particles were re-extracted from 12,947 micrographs using a 400-pixel box size. The particles were 3D classified into three different classes, from which 53,094 particles were selected for homogeneous refinement. Refinements were performed with C1 and C3 symmetry, both reaching 3.06 Å resolution. The C3 reconstruction was used for the final baseplate map.

For the short tail fiber reconstruction, the 53,094 particles from the C3 baseplate refinement were subjected to C3 symmetry expansion, followed by recentering of the tail fiber region using Volume Alignment Tools in CryoSPARC. The 159,281 symmetry-expanded subparticles were re-extracted from 12,332 micrographs using a 300-pixel box. Following reconstruction without imposed symmetry (C1), the subparticles were subjected to local refinement, yielding a final short tail fiber reconstruction at 3.26 Å resolution.

All reported resolutions were determined using the Fourier shell correlation (FSC) cutoff of 0.143. Data collection and processing statistics are provided in **Table 1**.

### Model building, refinement, and assessment

Using ModelAngelo (52), atomic models were predicted for each map. They were then cut down into asymmetric units and fit into cropped maps using ChimeraX (28). Those asymmetric units were then refined and validated iteratively by Coot (53), ISOLDE (54), and Phenix (55). The final models were evaluated by Molprobity (56). Refinement statistics are shown in Table 2. Domains of SfV proteins were analyzed using InterProScan (32). All proteins were visualized and compared in UCSF ChimeraX (28). Distances and dimensions, including donor–acceptor distances for predicted hydrogen bonds identified, were determined using the geometric distance and angle criteria implemented in ChimeraX (28).

**Table 2.** Model refinement statistics for the capsid, neck, helical tail, and baseplate.

| **Refinement Stats** | **Capsid** | **Neck** | **Helical Tail** | **Baseplate** | **Tail Fiber** |
|---|---|---|---|---|---|
| PDB ID | 36TR | 37WQ | 37WR | 37WS | 37ZL |
| *Bonds (RMSD)* |  |  |  |  |  |
| Length (Å) | 0.006 (0) | 0.005 (0) | 0.008 (0) | 0.008 (0) | 0.004 (0) |
| Angles (°) | 1.176 (0) | 1.143 (0) | 1.381 (0) | 0.703 (0) | 0.791 (0) |
| MolProbity score | 1.16 | 1.18 | 1.44 | 1.42 | 1.94 |
| Clash score | 2.68 | 3 | 2.31 | 4.11 | 12.80 |
| Rotamer outliers (%) | 1.32 | 0.8 | 1.43 | 0.93 | 1.19 |
| *Ramachandran plot (%)* |  |  |  |  |  |
| Outliers | 0 | 0.08 | 0 | 0.02 | 0 |
| Allowed | 2.06 | 2.33 | 4.47 | 3.41 | 3.89 |
| Favored | 97.94 | 97.59 | 95.53 | 96.58 | 96.11 |
| CC (volume) | 0.78 | 0.72 | 0.66 | 0.88 | 0.79 |

## Data Availability

EMDB and PDB accession numbers for SfV are as follows: capsid (EMD-77851, PDB 36TR); neck (EMD-78566, PDB 37WQ); helical tail (EMD-78567, PDB 37WR); baseplate (EMD-78568, PDB 37WS); tail fiber (EMD-78665, PDB 37ZL); and whole tail (EMD-78599, no model).

## Acknowledgements

This work was supported by funds from the University of Florida and by the National Institutes of Health grant R01 AI170608. The authors would like to thank the MSU RTSF Cryo-EM Core Facility for the use of and assistance with the Titan Krios. We also thank Dr. François-Xavier Weill for enabling this work through his gift of strain EW595/52. The content of this article is solely the responsibility of the authors and does not necessarily represent the official views of the National Institutes of Health.

## References

1. Elfadadny A, Ragab RF, Abou Shehata MA, Elfadadny MR, Farag A, Abd El-Aziz AH, Khalifa HO. 2024. Exploring Bacteriophage Applications in Medicine and Beyond. 3. Acta Microbiol Hell 69:167–179.

2. García-Cruz JC, Huelgas-Méndez D, Jiménez-Zúñiga JS, Rebollar-Juárez X, Hernández-Garnica M, Fernández-Presas AM, Husain FM, Alenazy R, Alqasmi M, Albalawi T, Alam P, García-Contreras R. 2023. Myriad applications of bacteriophages beyond phage therapy. PeerJ 11:e15272.

3. Baker S, The HC. 2018. Recent insights into Shigella: a major contributor to the global diarrhoeal disease burden. Curr Opin Infect Dis 31:449–454.

4. Khalil IA, Troeger C, Blacker BF, Rao PC, Brown A, Atherly DE, Brewer TG, Engmann CM, Houpt ER, Kang G, Kotloff KL, Levine MM, Luby SP, MacLennan CA, Pan WK, Pavlinac PB, Platts-Mills JA, Qadri F, Riddle MS, Ryan ET, Shoultz DA, Steele AD, Walson JL, Sanders JW, Mokdad AH, Murray CJL, Hay SI, Reiner RC. 2018. Morbidity and mortality due to shigella and enterotoxigenic Escherichia coli diarrhoea: the Global Burden of Disease Study 1990–2016. Lancet Infect Dis 18:1229–1240.

5. Zhang Y, Lin K. 2012. A phylogenomic analysis of Escherichia coli / Shigella group: implications of genomic features associated with pathogenicity and ecological adaptation. BMC Evol Biol 12:174.

6. Pupo GM, Lan R, Reeves PR. 2000. Multiple independent origins of Shigella clones of Escherichia coli and convergent evolution of many of their characteristics. Proc Natl Acad Sci U S A 97:10567–10572.

7. Subramanian S, Parent KN, Doore SM. 2020. Ecology, Structure, and Evolution of Shigella Phages. Annu Rev Virol 7:121.

8. Li F, Hou C-FD, Yang R, Whitehead R, Teschke CM, Cingolani G. 2022. High-resolution cryo-EM structure of the Shigella virus Sf6 genome delivery tail machine. Sci Adv 8:eadc9641.

9. Allison GE, Angeles D, Tran-Dinh N, Verma NK. 2002. Complete Genomic Sequence of SfV, a Serotype-Converting Temperate Bacteriophage of Shigella flexneri. J Bacteriol 184:1974–1987.

10. Huan P thi, Bastin DA, Whittle BL, Lindberg AA, Verma NK. 1997. Molecular characterization of the genes involved in O-antigen modification, attachment, integration and excision in *Shigella flexneri* bacteriophage SfV. Gene 195:217–227.

11. Ross W, Landy A. 1982. Bacteriophage lambda int protein recognizes two classes of sequence in the phage att site: characterization of arm-type sites. Proc Natl Acad Sci 79:7724–7728.

12. Jakhetia R, Talukder KA, Verma NK. 2013. Isolation, characterization and comparative genomics of bacteriophage SfIV: a novel serotype converting phage from Shigella flexneri. BMC Genomics 14:677.

13. Sun Q, Lan R, Wang Y, Wang J, Luo X, Zhang S, Li P, Wang Y, Ye C, Jing H, Xu J. 2011. Genesis of a novel Shigella flexneri serotype by sequential infection of serotype-converting bacteriophages SfX and SfI. BMC Microbiol 11:269.

14. Mavris M, Manning PA, Morona R. 1997. Mechanism of bacteriophage SfII-mediated serotype conversion in Shigella flexneri. Mol Microbiol 26:939–950.

15. Cheah KC, Beger DW, Manning PA. 1991. Molecular cloning and genetic analysis of the rfb region from Shigella flexneri type 6 in Escherichia coli K-12. FEMS Microbiol Lett 67:213–218.

16. Huan P thi, Whittle BL, Bastin DA, Lindberg AA, Verma NK. 1997. *Shigella flexneri* type-specific antigen V: cloning, sequencing and characterization of the glucosyl transferase gene of temperate bacteriophage SfV. Gene 195:207–216.

17. Hsu P-L, Ross W, Landy A. 1980. The λ phage att site: functional limits and interaction with Int protein. Nature 285:85–91.

18. Korres H, Mavris M, Morona R, Manning PA, Verma NK. 2005. Topological analysis of GtrA and GtrB proteins encoded by the serotype-converting cassette of Shigella flexneri. Biochem Biophys Res Commun 328:1252–1260.

19. Ardiccioni C, Clarke OB, Tomasek D, Issa HA, von Alpen DC, Pond HL, Banerjee S, Rajashankar KR, Liu Q, Guan Z, Li C, Kloss B, Bruni R, Kloppmann E, Rost B, Manzini MC, Shapiro L, Mancia F. 2016. Structure of the polyisoprenyl-phosphate glycosyltransferase GtrB and insights into the mechanism of catalysis. Nat Commun 7:10175.

20. Morgan RT, Motta S, Gil-Iturbe E, Bhattacharjee B, Anwar MT, Di Muccio G, Romagnoli A, Mishra B, Ashraf KU, Bang I, Di Marino D, Lowary TL, Quick M, Petrou VI, Stowell MHB, Nygaard R, Mancia F. 2025. Mechanistic snapshots of lipid-linked sugar transfer. Nat Commun 16:11044.

21. Rismondo J, Haddad TF, Shen Y, Loessner MJ, Gründling A. 2020. GtcA is required for LTA glycosylation in Listeria monocytogenes serovar 1/2a and Bacillus subtilis. Cell Surf 6:100038.

22. Topological characterisation and identification of critical domains within glucosyltransferase IV (GtrIV) of Shigella flexneri – PMC. https://pmc.ncbi.nlm.nih.gov/articles/PMC3259042/. Retrieved 31 March 2026.

23. Allison GE, Angeles DC, thi Huan P, Verma NK. 2003. Morphology of temperate bacteriophage SfV and characterisation of the DNA packaging and capsid genes: the structural genes evolved from two different phage families. Virology 308:114–127.

24. Caspar DL, Klug A. 1962. Physical principles in the construction of regular viruses. Cold Spring Harb Symp Quant Biol 27:1–24.

25. Zhou J, Wang L, Xiao H, Chen W, Liu Z, Song J, Zheng J, Liu H. 2025. In situ structures of the contractile nanomachine myophage Mu in both its extended and contracted states. J Virol 99:e02056–24.

26. Yang F, Jiang Y-L, Zhang J-T, Zhu J, Du K, Yu R-C, Wei Z-L, Kong W-W, Cui N, Li W-F, Chen Y, Li Q, Zhou C-Z. 2023. Fine structure and assembly pattern of a minimal myophage Pam3. Proc Natl Acad Sci 120:e2213727120.

27. Duda RL, Teschke CM. 2019. The amazing HK97 fold: versatile results of modest differences. Curr Opin Virol 36:9–16.

28. Pettersen EF, Goddard TD, Huang CC, Meng EC, Couch GS, Croll TI, Morris JH, Ferrin TE. 2021. UCSF ChimeraX: Structure visualization for researchers, educators, and developers. Protein Sci 30:70–82.

29. Sonani RR, Palmer LK, Esteves NC, Horton AA, Sebastian AL, Kelly RJ, Wang F, Kreutzberger MAB, Russell WK, Leiman PG, Scharf BE, Egelman EH. 2024. An extensive disulfide bond network prevents tail contraction in Agrobacterium tumefaciens phage Milano. Nat Commun 15:756.

30. Sanchez J-F, Lescar J, Chazalet V, Audfray A, Gagnon J, Alvarez R, Breton C, Imberty A, Mitchell EP. 2006. Biochemical and structural analysis of Helix pomatia agglutinin. A hexameric lectin with a novel fold. J Biol Chem 281:20171–20180.

31. McDonald IK, Thornton JM. 1994. Satisfying Hydrogen Bonding Potential in Proteins. J Mol Biol 238:777–793.

32. Hunter S, Apweiler R, Attwood TK, Bairoch A, Bateman A, Binns D, Bork P, Das U, Daugherty L, Duquenne L, Finn RD, Gough J, Haft D, Hulo N, Kahn D, Kelly E, Laugraud A, Letunic I, Lonsdale D, Lopez R, Madera M, Maslen J, McAnulla C, McDowall J, Mistry J, Mitchell A, Mulder N, Natale D, Orengo C, Quinn AF, Selengut JD, Sigrist CJA, Thimma M, Thomas PD, Valentin F, Wilson D, Wu CH, Yeats C. 2009. InterPro: the integrative protein signature database. Nucleic Acids Res 37:D211–D215.

33. Das RK, Pappu RV. 2013. Conformations of intrinsically disordered proteins are influenced by linear sequence distributions of oppositely charged residues. Proc Natl Acad Sci 110:13392–13397.

34. InterProScan 6: a modern large-scale protein function annotation pipeline | Bioinformatics Advances | Oxford Academic. https://academic.oup.com/bioinformaticsadvances/article/6/1/vbag141/8692470. Retrieved 4 November 2026.

35. Lhuillier S, Gallopin M, Gilquin B, Brasilès S, Lancelot N, Letellier G, Gilles M, Dethan G, Orlova EV, Couprie J, Tavares P, Zinn-Justin S. 2009. Structure of bacteriophage SPP1 head-to-tail connection reveals mechanism for viral DNA gating. Proc Natl Acad Sci U S A 106:8507–8512.

36. Wikoff WR, Liljas L, Duda RL, Tsuruta H, Hendrix RW, Johnson JE. 2000. Topologically Linked Protein Rings in the Bacteriophage HK97 Capsid. Science 289:2129–2133.

37. Huang RK, Khayat R, Lee KK, Gertsman I, Duda RL, Hendrix RW, Johnson JE. 2011. The Prohead-I structure of Bacteriophage HK97: Implications for Scaffold-mediated Control of Particle Assembly and Maturation. J Mol Biol 408:541–554.

38. Cardarelli L, Lam R, Tuite A, Baker LA, Sadowski PD, Radford DR, Rubinstein JL, Battaile KP, Chirgadze N, Maxwell KL, Davidson AR. 2010. The Crystal Structure of Bacteriophage HK97 gp6: Defining a Large Family of Head–Tail Connector Proteins. J Mol Biol 395:754–768.

39. Insights into a viral motor: the structure of the HK97 packaging termination assembly | Nucleic Acids Research | Oxford Academic. https://academic.oup.com/nar/article/51/13/7025/7192630. Retrieved 23 November 2026.

40. Chaban Y, Lurz R, Brasilès S, Cornilleau C, Karreman M, Zinn-Justin S, Tavares P, Orlova EV. 2015. Structural rearrangements in the phage head-to-tail interface during assembly and infection. Proc Natl Acad Sci U S A 112:7009–7014.

41. Valentová L, Füzik T, Nováček J, Hlavenková Z, Pospíšil J, Plevka P. 2024. Structure and replication of Pseudomonas aeruginosa phage JBD30. EMBO J 43:4384–4405.

42. Aksyuk AA, Leiman PG, Kurochkina LP, Shneider MM, Kostyuchenko VA, Mesyanzhinov VV, Rossmann MG. 2009. The tail sheath structure of bacteriophage T4: a molecular machine for infecting bacteria. EMBO J 28:821–829.

43. Aksyuk AA, Kurochkina LP, Fokine A, Forouhar F, Mesyanzhinov VV, Tong L, Rossmann MG. 2011. Structural Conservation of the Myoviridae Phage Tail Sheath Protein Fold. Structure 19:1885–1894.

44. Kondou Y, Kitazawa D, Takeda S, Tsuchiya Y, Yamashita E, Mizuguchi M, Kawano K, Tsukihara T. 2005. Structure of the Central Hub of Bacteriophage Mu Baseplate Determined by X-ray Crystallography of gp44. J Mol Biol 352:976–985.

45. Büttner CR, Wu Y, Maxwell KL, Davidson AR. 2016. Baseplate assembly of phage Mu: Defining the conserved core components of contractile-tailed phages and related bacterial systems. Proc Natl Acad Sci U S A 113:10174–10179.

46. Harada K, Yamashita E, Nakagawa A, Miyafusa T, Tsumoto K, Ueno T, Toyama Y, Takeda S. 2013. Crystal structure of the C-terminal domain of Mu phage central spike and functions of bound calcium ion. Biochim Biophys Acta 1834:284–291.

47. Suzuki H, Yamada S, Toyama Y, Takeda S. 2010. The C-terminal domain is sufficient for host-binding activity of the Mu phage tail-spike protein. Biochim Biophys Acta 1804:1738–1742.

48. Subramanian S, Kerns HR, Braverman SG, Doore SM. 2025. The structure of Shigella virus Sf14 reveals the presence of two decoration proteins and two long tail fibers. Commun Biol 8:222.

49. Huan P thi, Bastin DA, Whittle BL, Lindberg AA, Verma NK. 1997. Molecular characterization of the genes involved in O-antigen modification, attachment, integration and excision in *Shigella flexneri* bacteriophage SfV. Gene 195:217–227.

50. cryoSPARC: algorithms for rapid unsupervised cryo-EM structure determination | Nature Methods. https://www.nature.com/articles/nmeth.4169. Retrieved 27 June 2024.

51. Pettersen EF, Goddard TD, Huang CC, Couch GS, Greenblatt DM, Meng EC, Ferrin TE. 2004. UCSF Chimera—A visualization system for exploratory research and analysis. J Comput Chem 25:1605–1612.

52. Jamali K, Käll L, Zhang R, Brown A, Kimanius D, Scheres SHW. 2024. Automated model building and protein identification in cryo-EM maps. Nature 628:450–457.

53. Casañal A, Lohkamp B, Emsley P. 2020. Current developments in Coot for macromolecular model building of Electron Cryo-microscopy and Crystallographic Data. Protein Sci Publ Protein Soc 29:1069–1078.

54. ISOLDE: Bringing structural biology to life. https://tristanic.github.io/isolde/documentation/. Retrieved 14 August 2026.

55. Adams PD, Afonine PV, Bunkóczi G, Chen VB, Davis IW, Echols N, Headd JJ, Hung L-W, Kapral GJ, Grosse-Kunstleve RW, McCoy AJ, Moriarty NW, Oeffner R, Read RJ, Richardson DC, Richardson JS, Terwilliger TC, Zwart PH. 2010. PHENIX: a comprehensive Python-based system for macromolecular structure solution. Acta Crystallogr D Biol Crystallogr 66:213–221.

56. Chen V, Arendall W, Headd J, Keedy D, Immormino R, Kapral G, Murray L, Richardson J, Richardson D. 2010. MolProbity: All-Atom Structure Validation for Macromolecular Crystallography. Acta Crystallogr D Biol Crystallogr 66:12–21.

